# Liking and finding research personally important: Task values are uniquely associated with undergraduates’ intentions to pursue research careers

**DOI:** 10.64898/2026.12.15.774429

**Authors:** Trevor T. Tuma, Erin L. Dolan

**Affiliations:** Department of Biochemistry & Molecular Biology, 120 E. Green Street, University of Georgia, Athens, GA 30602, USA

**Keywords:** Undergraduate research, career intentions, situated expectancy-value theory, task values, research self-efficacy

## Abstract

Undergraduate research is thought to influence students’ motivations to pursue particular career paths. Yet, which motivational beliefs relate to which career intentions is rarely examined. Drawing on situated expectancy-value theory, we surveyed 759 undergraduates at eight US institutions at the start and end of a course-based or apprenticeship-style research experience. Undergraduates’ research self-efficacy rose, intrinsic value and personal importance of research declined, and opportunity costs of research rose, while their career intentions stayed stable on average. After accounting for baseline beliefs and intentions, only end-of-research intrinsic value and personal importance of research were uniquely associated with intentions to pursue a research career. Their research self-efficacy was not uniquely associated with any career intention. These patterns did not differ reliably between course-based and apprenticeship-style experiences. These findings suggest that students’ enjoyment and personal valuing of research, rather than their research self-efficacy, may distinguish those who intend to pursue research careers.

## INTRODUCTION

Undergraduate research experiences are widely championed as avenues for recruiting and retaining students in science (Linn et al., 2015; National Academies of Sciences, Engineering, and Medicine, 2017; Russell et al., 2007). Long-term studies with comparison groups have linked sustained undergraduate research involvement with persistence in science, both in course-based undergraduate research experiences (CUREs) and in apprenticeship-style experiences (UREs) in faculty members’ research groups (Eagan et al., 2013; Hernandez, Woodcock, et al., 2018; Rodenbusch et al., 2016; Woodcock et al., 2026). A common explanation for these benefits is motivational. That is, participation in research is thought to change students’ beliefs about research, and those beliefs are thought to shape whether students pursue scientific careers (Corwin et al., 2015; Robnett et al., 2015). Yet few studies have asked *which* motivational beliefs are associated with students’ career intentions during research experiences, or whether those beliefs function in the same way across different kinds of research experiences.

### Situated Expectancy-Value Theory

Situated Expectancy-Value Theory (SEVT) offers a useful lens for understanding how students’ motivational beliefs relate to their academic choices and career decisions (Eccles & Wigfield, 2020; Lauermann et al., 2017; Rosenzweig et al., 2021). SEVT holds that an individual’s achievement-related choices, such as which career to pursue, are shaped by two broad classes of belief: competence-related and value-related (Eccles & Wigfield, 2020; Wigfield & Eccles, 2000). Competence-related beliefs reflect whether people believe they can be successful at a task or in a domain, and value beliefs reflect their perceptions of the benefits and costs of engaging in the task. In the context of undergraduate research, these beliefs answer two questions: “Can I do research?” and “Is doing research worth it?”

Competence-related beliefs include expectancies for success, or how well students think they will do on an upcoming task such as completing a research project, and ability self-concept, or how good they think they are in a domain such as research (Eccles & Wigfield, 2020). Studies of undergraduate research usually measure competence beliefs as research self-efficacy, a closely related construct, by asking students how confident they are that they can carry out a range of research tasks, such as designing experiments or interpreting results (Bandura, 1997; Estrada et al., 2011; Robnett et al., 2015). We follow this approach. Value beliefs similarly capture different perceptions of the benefits and costs of engaging in a task or domain, known as task values (Eccles & Wigfield, 2020). Intrinsic value is personal interest, enjoyment, or satisfaction one might experience by engaging in the task. Attainment value is perceived importance of the task (Wigfield et al., 2017), including the importance of doing it well (i.e., importance of achievement) and the task’s relevance to who an individual is or wants to be (i.e., personal importance; Gaspard et al., 2015). Utility value reflects how useful a task is for one’s goals, which can include a future job (job utility), everyday life (life utility), or one’s community (social utility) (Gaspard et al., 2015). Cost reflects what an individual perceives they must give up to engage with a task, such as other valued activities (i.e., opportunity cost) (Flake et al., 2015; Jiang et al., 2018). Students’ expectancies and task values predict their intentions to pursue STEM-related careers and the careers they later choose (Eccles & Wang, 2016; Guo et al., 2016; Lauermann et al., 2017; Perez et al., 2014; Rosenzweig et al., 2021; Wille et al., 2020).

### Motivational beliefs during undergraduate research

SEVT makes two predictions that are especially relevant for understanding how students’ motivation during undergraduate research may relate to their career intentions. First, competence-related beliefs and task values are expected to play different roles. Competence-related beliefs tend to predict how well people perform, such as their grades or test scores, more strongly, whereas task values tend to predict choices, such as which courses and careers to pursue (Guo et al., 2016; Meece et al., 1990; reviewed in Eccles & Wigfield, 2020). Second, beliefs are situated and specific: they form through experiences with particular tasks in particular contexts, and beliefs about a task relate most closely to choices about that task (Bong, 2001; Eccles & Wigfield, 2020). Undergraduate research is one such task, and it takes place in a particular research group, program, or institution. Students’ beliefs about research should therefore relate more closely to their intentions to pursue research careers than to broader intentions to pursue science.

Research experience provides the direct, situated experience that can shape students’ expectancy and value beliefs about research. Indeed, participation in research is consistently associated with gains in research self-efficacy (Adedokun et al., 2013; Hess et al., 2023; Robnett et al., 2015). This pattern is consistent with theory that successfully performing a challenging task builds self-efficacy (Bandura, 1997), and has been demonstrated in research on CUREs and UREs (Zhang et al., 2026). Far less is known about how students’ task values for research change. Ceyhan & Tillotson (2020) explored students’ research task values qualitatively, describing how early undergraduate researchers valued research for its own sake (intrinsic value) and also perceived opportunity costs of doing research. However, this research did not explore change in task values over time or across contexts. Studies in non-research settings show that students’ task values decline and their cost perceptions rise over a semester and across college (Benden & Lauermann, 2022; Kosovich et al., 2017; Robinson et al., 2019; Totonchi et al., 2021). Research experiences could counter these declines by offering opportunities to engage in meaningful tasks related to students’ interests (Corwin et al., 2015; Hanauer & Dolan, 2014). Alternatively, research experiences could further dampen students’ task values and exacerbate their cost perceptions by exposing students to the slow pace, failure, and time demands of research (Corwin et al., 2015).

Whether changes in these motivational beliefs relate to students’ career intentions is also unresolved. Motivationally designed science programs can foster students’ task values, which in turn predict later intentions to pursue research careers (Linnenbrink-Garcia et al., 2018). Yet, studies of single research experiences often find that students’ career plans change little, particularly among students who enter with firmly established plans (Hess et al., 2023; Lopatto, 2007; McDevitt et al., 2016). Other research suggests that research self-efficacy, while important, may not be sufficient to sustain scientific career intentions once students’ identification with science and endorsement of the values of the scientific community are taken into account (Estrada et al., 2011). Collectively, these results suggest that students’ motivational beliefs may differ in ways that relate to their career intentions, and that the beliefs that change most may not be those most closely tied to students’ career plans.

### CUREs and UREs as contexts for motivational development

The situated emphasis of SEVT also raises the question of whether the same beliefs matter in the same ways across different kinds of research experiences. For example, instructors, mentors, and peers (“socializers”) can shape the beliefs students form as well as which beliefs become relevant to their choices (Eccles & Wigfield, 2020). From an SEVT perspective, CUREs and UREs represent distinct contexts that differ in ways that may have implications for students’ motivation to engage in research. For example, CUREs and UREs differ in how students come to participate in research (Auchincloss et al., 2014). Students in CUREs enroll in a course, whereas students in UREs typically seek out and are selected to join a research group, a process that depends in part on students’ existing research interests and social capital (Zajic, Tuma, et al., 2026). URE students may therefore arrive with more crystallized intentions than CURE students. CUREs and UREs also differ in their structure. CURE students work alongside classmates and under the guidance of an instructor, whereas URE students join a research group and are often mentored by graduate students, postdoctoral researchers, and/or faculty (Joshi et al., 2019). Finally, CUREs and UREs differ in affording students exposure to research careers. URE students observe the daily work and career paths of researchers firsthand, and these researchers in turn shape students’ career intentions by modeling and transmitting the values of the scientific community (Hernandez, Hopkins, et al., 2018). CURE students are less likely to have this firsthand access because CUREs are often taught as laboratory courses in more typical classroom spaces (Auchincloss et al., 2014).

These differences lead to competing hypotheses about how students’ motivational beliefs relate to their career intentions in each context. On the one hand, beliefs about research may be more closely tied to research career intentions in UREs. In a research lab, professional research and researchers are readily observable. As a result, URE students’ beliefs about their research abilities and the value they place on research may more directly inform whether they see a research career as a good fit. On the other hand, CURE students are less selected and may hold less settled career plans. Thus, the beliefs they form during the experience may have more room to inform their career intentions, whereas URE students may arrive with more settled plans that their experiences are less likely to change. A third possibility is that both CUREs and UREs shape students’ beliefs and intentions in similar ways. CUREs are designed to engage students in the same core practices as apprenticeship-style research (Auchincloss et al., 2014). Thus, the relevance of students’ beliefs to their intentions may be driven largely by what students do, rather than the context in which they do it.

Although a growing number of studies have compared CUREs and UREs, these comparisons have focused primarily on mean differences in outcomes (Jordan et al., 2014; Shaffer et al., 2014). Less attention has been given to whether the beliefs that inform students’ career intentions are similar across formats. This distinction is important theoretically and practically. Theoretically, SEVT proposes that motivation is situated (Eccles & Wigfield, 2020). If the context of a research experience shapes students’ beliefs, it may also shape which beliefs matter for their career decisions. Practically, institutions increasingly rely on CUREs to extend research experiences to students who would not otherwise have access to research, based on a small body of evidence that CURE and URE students engage in similar research tasks (Mendez et al., 2025), report similar affective gains (Shapiro et al., 2015), and grow in self-efficacy in both formats (Zhang et al., 2026). Instructors and research mentors have limited time and must decide which aspects of students’ motivation to support, such as building their confidence in their research skills or helping them see the value of research for their goals. If the same beliefs are associated with career intentions in both formats, strategies developed in one setting should transfer to the other. If different beliefs matter in each format, CUREs and UREs may need to be designed to support different beliefs. The present study addresses this question by examining whether students’ competence-related beliefs and task values are associated with their career intentions to the same degree in CUREs and UREs.

### The Present Study

Using data from a longitudinal study of students in CUREs and UREs, we examined how undergraduates’ research self-efficacy and research task values related to their career intentions during a semester of research. Specifically, we asked:

1. Which motivational beliefs about research are uniquely associated with students’ career intentions at the end of a semester of research, after accounting for their beliefs and intentions at the start of the semester?
2. Do these associations differ across intentions to pursue a graduate degree in science, a career in science, and a career involving scientific research?
3. Do these associations differ between CUREs and UREs?

To address these questions, we modeled research self-efficacy and each task value component as distinct constructs and estimated the association of each with each career intention. SEVT’s predictions suggested two patterns. If task values shape choices more than competence-related beliefs do, task values should show stronger associations with intentions than research self-efficacy (research question 1). If beliefs are task-specific, beliefs about research should be most closely associated with intentions to pursue a research career, versus other career intentions (research question 2). Given the competing predictions for CUREs and UREs, we did not specify a direction for differences between them (research question 3). To situate the associations, we also describe how students’ beliefs and intentions changed over the semester.

## METHODS

This study was reviewed and determined to be exempt by the University of Georgia Institutional Review Board (PROJECT00000870). Data are not publicly available because of participant privacy restrictions.

### Participants and context

The participants (*n* = 759 undergraduates) were engaging in CUREs (*n =* 545) or UREs (*n* = 213) at eight institutions in the United States. Six institutions are public doctoral universities with very high research activity, one is a public doctoral university with high research activity, and one is a public master’s-level university. Participants identified as female (78%) or male (20%) and as Asian (28%), Black (6%), Latina/o or Hispanic (14%), multiracial (12%), or White (38%). Most had a parent with a bachelor’s (24%) or advanced degree (48%); 14% reported no parent with any college education. About half (49%) had no prior research experience, 24% had completed one prior term of research, and 26% had completed two or more (Table 1).

**Table 1.** Characteristics of participating students (n = 759)

| **Description** | ***n* (%)** |
|---|---|
| **Sex** |  |
| Female | 593 (78%) |
| Male | 151 (20%) |
| Not reported | 15 (2%) |
| **Race and ethnicity** |  |
| Asian | 215 (28%) |
| Black or African American | 47 (6%) |
| Latina/o or Hispanic | 110 (14%) |
| Multiracial | 93 (12%) |
| White | 285 (38%) |
| Not reported | 9 (1%) |
| **Highest parental education** |  |
| No college | 107 (14%) |
| Some college | 83 (11%) |
| Bachelor's degree | 185 (24%) |
| Advanced degree | 368 (48%) |
| Not reported | 16 (2%) |
| **Research experience type** |  |
| Course-based (CURE) | 545 (72%) |
| Apprenticeship-style (URE) | 213 (28%) |
| Not reported | 1 (<1%) |
| **Prior terms of research experience** |  |
| 0 | 373 (49%) |
| 1 | 182 (24%) |
| 2 | 76 (10%) |
| 3 | 41 (5%) |
| 4 or more | 77 (10%) |
| Not reported | 10 (1%) |

*Note.* Percentages are of the analytic sample (*n* = 759) and may not sum to 100 because of rounding. Students who selected more than one race or ethnicity are reported as multiracial.

### Procedure

Data from the present study were part of a larger longitudinal study examining CUREs and UREs. Other aspects of the larger study have been reported elsewhere (Mendez et al., 2025; Zhang et al., 2026). The present study focuses on a subset of these students and examines how students’ motivational beliefs about research, defined in accordance with SEVT, relate to their career intentions, which has not been reported. Data for this study were collected via two online surveys at the beginning and end of a semester of research (see Mendez et al., 2025 for details of this procedure). Of the 759 students, 590 students (78% of the baseline sample) completed the end-of-semester survey. On both surveys, undergraduates completed items (described below) assessing their motivational beliefs, career intentions, and sociodemographic information.

### Measures

All measures were administered at both time points, and all items are reported in the Supplemental Materials.

#### Research self-efficacy

Students rated their confidence in completing six research tasks, such as *“Generate a research question to answer,”* from 1 (not confident at all) to 6 (completely confident) (Chemers et al., 2011; Estrada et al., 2011). The scale was developed to measure scientific self-efficacy; we refer to it as research self-efficacy because its items describe research tasks (Adedokun et al., 2013; Zhang et al., 2026).

#### Value beliefs

Students rated statements measuring three value beliefs about research from 1 (completely disagree) to 6 (completely agree). We measured intrinsic value (four items; “*I like doing research”*), and two facets of attainment value: importance of achievement (three items analyzed; *“Being good at research means a lot to me”*) and personal importance (five items analyzed; *“Research is very important to me personally”*). One additional item for each facet was administered but removed before analysis (see *Analytical Strategy*). Items were adapted from established measures by replacing the academic subject (e.g., math) with “research” (Gaspard et al., 2015).

#### Utility beliefs

Students rated statements measuring three utility beliefs about research from 1 (completely disagree) to 6 (completely agree): social utility (three items, such as “*Being well versed in research will prepare me to help my community”*), job utility (three items, such as *“Learning how to conduct research is worthwhile because it improves my career prospects”*), and life utility (three items, such as *“Research will help me in my life”).* These items were adapted from measures of utility value in math (Gaspard et al., 2015).

#### Opportunity cost

Students rated statements about what they would have to give up to do research from 1 (completely disagree) to 6 (completely agree) on three items (*“I have to give up a lot to do well in research”*). These items were adapted from the loss-of-valued-alternatives subscale, one of the four dimensions in Flake and colleagues’ (2015) measure of cost.

#### Career intentions

Students reported their intentions to pursue (a) a graduate degree in science, (b) a career in science, and (c) a career involving scientific research (e.g., *To what extent do you intend to pursue a career involving scientific research?*), from 1 (I definitely will not) to 7 (I definitely will) (Estrada et al., 2011). Each intention was measured with a single item and analyzed as a separate outcome. Career intentions are closely linked to students’ motivational beliefs and to the careers they later pursue (Lauermann et al., 2017; Perez et al., 2014).

#### Covariates

Students reported their sex, race and ethnicity, parental education (i.e., the highest level of education attained by either parent), and number of prior terms of research experience.

### Analytical Strategy

We conducted all analyses in R using the lavaan package (Rosseel, 2012). We used robust maximum likelihood estimation with full information maximum likelihood to handle missing data. We evaluated model fit with robust versions of the comparative fit index (CFI), Tucker–Lewis index (TLI), and root mean square error of approximation (RMSEA), and with the standardized root mean square residual (SRMR), interpreting them as descriptions of fit rather than against fixed cutoffs (Lai & Green, 2016; Marsh et al., 2004).

#### Preliminary analyses

Students who did not complete the end-of-semester survey (*n* = 169) did not differ from those who did (*n* = 590) on any baseline belief, background characteristic, or experience type (all |*d*| *≤* 0.15; Supplemental Materials). In confirmatory factor analyses (CFAs), two items were removed because each was only weakly related to the other items measuring the same belief (i.e., low factor loadings; Supplemental Materials). One asked about grades in research courses rather than research itself (*“Good grades in research courses are very important to me”*), and the other was negatively worded (*“Research is not meaningful to me”*). We then fit a longitudinal CFA of all 16 belief factors (8 per time point), allowing each item’s residual to correlate with the same item at the other time point, since students answered identical items on both surveys.

Before comparing beliefs across time or groups, we tested whether the measures functioned equivalently (i.e., measurement invariance; Vandenberg & Lance, 2000). We tested configural, metric (equal loadings), and scalar (equal intercepts) invariance across time, and configural and metric invariance across CUREs and UREs. We considered each step supported if adding the constraints did not meaningfully worsen model fit (i.e., CFI decreased by no more than .010 and RMSEA increased by no more than .015; Chen, 2007). Equal loadings and intercepts across time and equal loadings across CUREs and UREs did not meaningfully worsen fit (all ΔCFI ≥ −.003, ΔRMSEA ≤ .001; Supplemental Materials), indicating that the items measured each belief in the same way over time and across formats. Given scalar invariance across time, we describe change in beliefs over the semester using paired comparisons of each student’s observed scores at the two time points, expressed as standardized mean change (*d_z_*).

#### Primary models (Research questions 1 and 2)

We used structural equation modeling (SEM) to disentangle the unique associations of each motivational belief with intentions while accounting for measurement error and the interrelationships among beliefs. Specifically, we fit one model for each of the three career intentions, retaining the longitudinal measurement model with equal factor loadings across time and correlated residuals for corresponding items across surveys. In each model, the end-of-semester intention was predicted from all eight beliefs measured at the beginning of the semester, all eight beliefs measured at the end, and the intention measured at the beginning. Each end-of-semester coefficient therefore describes how strongly a belief was uniquely associated with the end-of-semester intention among students who started with the same beliefs and intention and who held the same levels of the other end-of-semester beliefs. This approach allowed us to distinguish the contribution of each belief from those of other motivational beliefs and from differences that were already present at the beginning of the semester. Models also included sex, race and ethnicity, parental education, and prior research experience as covariates. Students were nested within eight institutions, and their responses showed modest clustering by institution (ICCs of up to .08). To account for institution-level differences, we included institution fixed effects, such that associations were estimated from variation among students within the same institution (McNeish & Kelley, 2019). Baseline intentions, the covariates, and the institution indicators were allowed to correlate with all latent beliefs.

#### CURE versus URE comparisons (Research question 3)

To examine whether these associations differed between CUREs and UREs, we initially sought to estimate the primary SEM in both groups. Given the complexity of the model (i.e., 16 latent beliefs) and smaller URE sample (*n* = 213), our model had too many parameters to estimate reliably and could not be estimated once institution fixed effects were included. We therefore used two-stage path analysis (Lai & Hsiao, 2022), which separates the estimation of the measurement and structural models, reducing the number of estimated parameters while retaining the distinction among beliefs and accounting for measurement error. In the first stage, we estimated each student’s score on each belief and how precisely each belief was measured (i.e., factor scores and their error variances), holding factor loadings equal across time and groups. In the second stage, we used these scores to estimate the primary structural model in CUREs and UREs simultaneously (*n* = 758), fixing the measurement error variances and covariances at their first-stage estimates and allowing the regression coefficients to differ between groups. We then tested whether the eight associations between end-of-semester beliefs and intentions, considered collectively, differed between groups (i.e., an omnibus Wald test). We also tested individual differences in unstandardized regression coefficients, using the Benjamini-Hochberg procedure (Benjamini & Hochberg, 1995) to control the false discovery rate across 17 coefficient comparisons for each career intention. We used the same two-stage approach, with all three intentions in one model and beliefs on a common metric, to test whether intrinsic value and personal importance were more strongly associated with research career intentions than self-efficacy was (Wald tests).

## RESULTS

At the beginning of the semester, students who completed both surveys reported moderate research self-efficacy (*M* = 3.88), fairly high task values for research (*Ms* = 4.76–5.32 on the 1–6 scales), and low opportunity cost (*M* = 2.82) on average (Table 2). Students also reported high career intentions, particularly intentions to pursue a science career (*M* = 6.51 on the 1–7 scale), for which 65% of students chose the highest response. Students’ intentions to pursue a graduate degree in science (*M* = 5.81) and a career involving research (*M* = 5.15) were lower and more variable (*SDs* = 1.49 and 1.42).

**Table 2.**
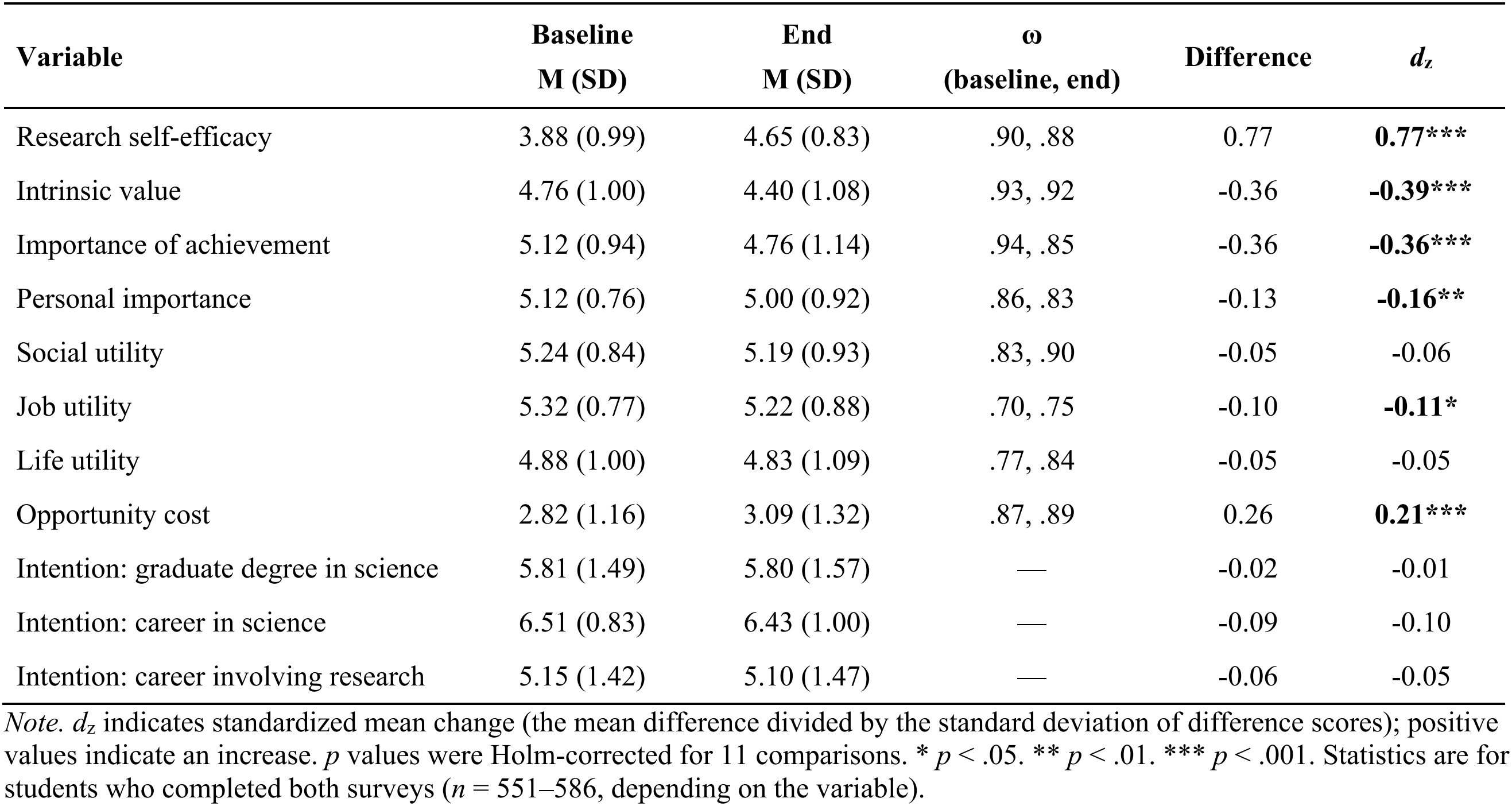
Means, reliability, and change in research self-efficacy, task values, and career intentions from beginning to the end of a semester of research.

| **Variable** | **Baseline<br>M (SD)** | **End<br>M (SD)** | **ω<br>(baseline, end)** | **Difference** | ***d*<sub>z</sub>** |
|---|---|---|---|---|---|
| Research self-efficacy | 3.88 (0.99) | 4.65 (0.83) | .90, .88 | 0.77 | **0.77\*\*\*** |
| Intrinsic value | 4.76 (1.00) | 4.40 (1.08) | .93, .92 | -0.36 | **-0.39\*\*\*** |
| Importance of achievement | 5.12 (0.94) | 4.76 (1.14) | .94, .85 | -0.36 | **-0.36\*\*\*** |
| Personal importance | 5.12 (0.76) | 5.00 (0.92) | .86, .83 | -0.13 | **-0.16\*\*** |
| Social utility | 5.24 (0.84) | 5.19 (0.93) | .83, .90 | -0.05 | -0.06 |
| Job utility | 5.32 (0.77) | 5.22 (0.88) | .70, .75 | -0.10 | **-0.11\*** |
| Life utility | 4.88 (1.00) | 4.83 (1.09) | .77, .84 | -0.05 | -0.05 |
| Opportunity cost | 2.82 (1.16) | 3.09 (1.32) | .87, .89 | 0.26 | **0.21\*\*\*** |
| Intention: graduate degree in science | 5.81 (1.49) | 5.80 (1.57) | — | -0.02 | -0.01 |
| Intention: career in science | 6.51 (0.83) | 6.43 (1.00) | — | -0.09 | -0.10 |
| Intention: career involving research | 5.15 (1.42) | 5.10 (1.47) | — | -0.06 | -0.05 |

*Note.* *d*<sub>z</sub> indicates standardized mean change (the mean difference divided by the standard deviation of difference scores); positive values indicate an increase. *p* values were Holm-corrected for 11 comparisons. \* *p* < .05. \*\* *p* < .01. \*\*\* *p* < .001. Statistics are for students who completed both surveys (*n* = 551–586, depending on the variable).

Students’ end-of-semester task values were positively correlated with each end-of-semester intention (*rs* = .21–.52). Their end-of-semester research self-efficacy was more weakly correlated with each intention (*rs* = .18–.24), and their end-of-semester perceptions of the opportunity costs of research were unrelated to all three intentions (*|r|s* ≤ .03). Thus, students’ beliefs about research were most closely related to their intentions to pursue research careers specifically (*rs* = .24–.52, vs. .18–.35 for the other intentions), and their task values were more closely related to their intentions than their self-efficacy was. The same pattern was observed at the beginning of the semester (see Supplemental Materials).

Students’ beliefs changed in different directions over the semester (Table 2). Research self-efficacy increased substantially (*d*_z_ = 0.77). In contrast, intrinsic value (*d*_z_ = –0.39), importance of achievement (*d*_z_ = –0.36), personal importance (*d*_z_ = –0.16), and job utility (*d*_z_ = –0.11) declined, and opportunity cost increased (*d*_z_ = 0.21). Social utility and life utility did not change, and career intentions remained stable on average. Average change masked considerable differences among students. Each belief and intention was only moderately stable from the beginning to the end of the semester, *rs* = .41 (research self-efficacy) to .61 (research career intentions), and students changed in both directions.

Baseline intentions were the strongest predictor of each end-of-semester intention (β = .47–.51; Table 3). Beyond baseline intentions and beliefs, two end-of-semester beliefs were uniquely associated with intentions to pursue a career involving research (Figure 1). Students who ended the semester with higher personal importance of research (β = .31, 95% CI [.06, .57]) and higher intrinsic value for research (β = .18, 95% CI [.04, .31]) also reported stronger research career intentions than students with the same baseline beliefs and intentions. Both associations were stronger than that of end-of-semester research self-efficacy (intrinsic value: χ²[1] = 6.12, *p* = .013; personal importance: χ²[1] = 8.12, *p* = .004). The coefficient for end-of-semester social utility was negative (β = −.18, 95% CI [−.37, .00], *p* = .056), but social utility was positively correlated with research career intentions (*r* = .39). This result indicates that the coefficient likely reflects suppression among highly correlated utility factors rather than a substantive negative association.

**Figure 1.**
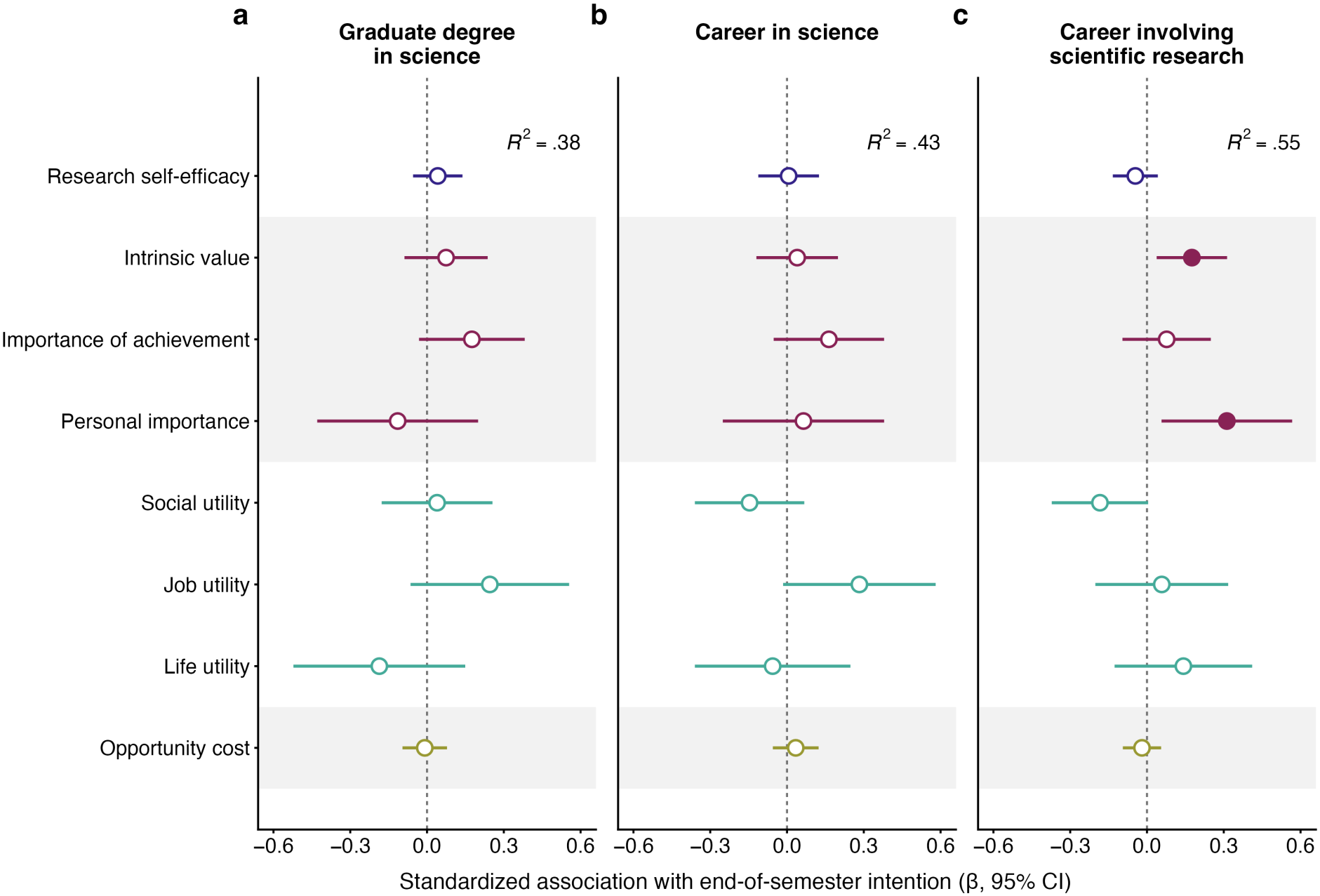
Unique associations of end-of-semester beliefs about research with end-of-semester career intentions. *Note.* Points are standardized coefficients (β) and lines are 95% confidence intervals for intentions to pursue (a) a graduate degree in science, (b) a career in science, and (c) a career involving scientific research, each from a separate model. Each coefficient compares students who began the semester with the same beliefs and intentions, holding the other end-of-semester beliefs, background characteristics, and institution constant. Filled symbols mark associations where *p* < .05; open symbols indicate associations that were not statistically significant. *R²* is the proportion of variance in each end-of-semester intention explained by the model.

**Table 3.** Unique associations of baseline and end-of-semester beliefs with end-of-semester career intentions.

| **Predictor** | **Graduate degree in science** |  | **Career in science** |  | **Career involving scientific research** |  |
|  | *β* | 95% CI | *β* | 95% CI | *β* | 95% CI |
|---|---|---|---|---|---|---|
| Baseline intention | .47*** | [.37, .57] | .51*** | [.40, .61] | .50*** | [.42, .59] |
| Intrinsic value (baseline) | −.04 | [−.18, .10] | −.02 | [−.17, .12] | .01 | [−.14, .15] |
| Intrinsic value (end) | .07 | [−.09, .24] | .04 | [−.12, .20] | .18* | [.04, .31] |
| Importance of achievement (baseline) | −.15 | [−.38, .08] | −.14 | [−.36, .09] | −.04 | [−.22, .14] |
| Importance of achievement (end) | .18 | [−.03, .38] | .16 | [−.05, .38] | .08 | [−.10, .25] |
| Personal importance (baseline) | .22 | [−.19, .62] | .15 | [−.19, .50] | −.20 | [−.51, .11] |
| Personal importance (end) | −.11 | [−.43, .20] | .06 | [−.25, .38] | .31* | [.06, .57] |
| Social utility (baseline) | −.06 | [−.26, .14] | .02 | [−.17, .21] | −.02 | [−.18, .15] |
| Social utility (end) | .04 | [−.18, .26] | −.15 | [−.36, .07] | −.18 | [−.37, .00] |
| Job utility (baseline) | −.03 | [−.38, .32] | .20 | [−.19, .58] | −.01 | [−.31, .29] |
| Job utility (end) | .25 | [−.06, .56] | .28 | [−.02, .58] | .06 | [−.20, .32] |
| Life utility (baseline) | .03 | [−.38, .44] | −.29 | [−.67, .09] | .04 | [−.26, .34] |
| Life utility (end) | −.19 | [−.52, .15] | −.06 | [−.36, .25] | .14 | [−.13, .41] |
| Opportunity cost (baseline) | .01 | [−.08, .10] | −.06 | [−.15, .02] | .03 | [−.05, .11] |
| Opportunity cost (end) | −.01 | [−.10, .08] | .03 | [−.06, .12] | −.02 | [−.09, .06] |
| Research self-efficacy (baseline) | .02 | [−.08, .12] | .01 | [−.09, .11] | .05 | [−.04, .15] |
| Research self-efficacy (end) | .04 | [−.05, .14] | .01 | [−.11, .12] | −.05 | [−.13, .04] |
| *R²* | .38 |  | .43 |  | .55 |  |

*Note.* *β* = standardized coefficient; CI = confidence interval. Coefficients are from three structural equation models, one per intention. Each end-of-semester intention was regressed on the baseline intention and on eight latent beliefs measured at baseline and at the end of the semester, adjusting for sex, race and ethnicity, parental education, prior research experience, and institution fixed effects (coefficients not shown). Robust maximum likelihood with full information maximum likelihood; *n* = 759. Robust model fit for the three models (graduate degree; career in science; career involving scientific research): χ²(2510) = 5482.5, 5480.1, and 5581.4; CFI = .904, .905, and .903; TLI = .885, .886, and .884; RMSEA = .042, .042, and .043; SRMR = .045, .045, and .048. The same models without covariates and institution indicators: CFI = .949, .948, and .947; TLI = .942, .941, and .940; RMSEA = .037, .037, and .038; SRMR = .041, .041, and .042. *p* < .001 for all χ² tests.

No belief was uniquely associated with intentions to pursue a graduate degree or a science career. The coefficients closest to significance were for end-of-semester importance of achievement (graduate degree: β = .18, 95% CI [−.03, .38], *p* = .096) and job utility value (science career: β = .28, 95% CI [−.02, .58], *p* = .063). Several utility coefficients for these outcomes were moderate in size but imprecisely estimated given the wide confidence intervals that included zero. Research self-efficacy was not uniquely associated with any intention at either time point (all |β| ≤ .05), nor was opportunity cost (all |β| ≤ .06). No baseline belief was uniquely associated with any intention, although some baseline coefficients were moderate in size and imprecise (e.g., baseline life utility for science career intentions, β = −.29, 95% CI [−.67, .09]).

The associations between end-of-semester beliefs and intentions did not differ between CUREs and UREs (Figure 2) for intentions to pursue a graduate degree (χ²[8] = 8.19, *p* = .42) or a research career (χ²[8] = 5.65, *p* = .69). For intentions to pursue a science career, the test was at the threshold of significance (χ²[8] = 15.53, *p* = .050), but no individual path differed after correction for multiple comparisons, and the result varied across specifications (*p* = .032–.092 across two-stage models; *p* = .22 in the full multigroup model). We therefore regard this as weak and unstable evidence of a group difference.

**Figure 2.**
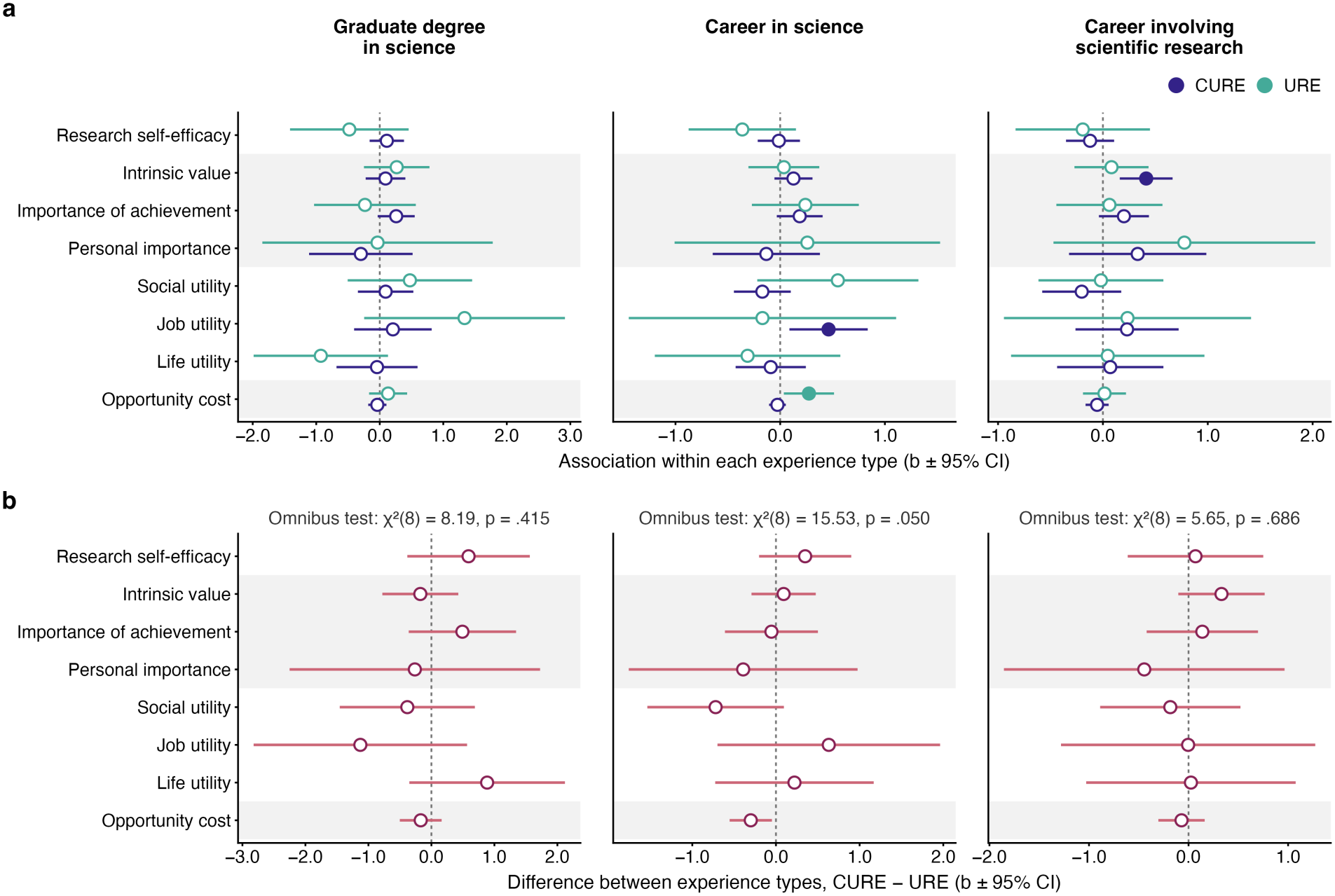
Comparison of belief–intention associations between course-based (CURE) and apprenticeship-style (URE) research experiences. Note. (a) Associations of each end-of-semester belief with each end-of-semester intention, shown separately for students in CUREs (indigo; *n* = 545) and URE (teal; *n* = 213). Filled symbols indicate associations that differed from zero (*p* < .05). (b) Difference in each association between CUREs and UREs (CURE – URE). An association that is significant in one group but not the other in (a) does not by itself show a group difference; (b) provides that comparison. The test above each column asks whether the eight associations, taken together, differed between groups. No individual difference remained significant after correction for multiple comparisons. Points are unstandardized coefficients (*b)* with 95% confidence intervals from models that account for students’ beliefs and intentions at the start of the semester, background characteristics, and institution.

## DISCUSSION

Our results show that the beliefs associated with undergraduates’ intentions to pursue research careers were not the beliefs that changed most during research. Students’ research self-efficacy increased more than any other belief and was positively correlated with their research career intentions (*r* = .24). Yet, students’ research self-efficacy was not uniquely associated with any intention once students’ task values and starting intentions were taken into account. This pattern parallels evidence that science self-efficacy is not uniquely associated with students’ science career intentions or persistence once their science identity and endorsement of the scientific community’s values are considered (Estrada et al., 2011, 2018). It also qualifies studies linking research self-efficacy to research career intentions (Adedokun et al., 2013; Byars-Winston & Rogers, 2019; Chemers et al., 2011), which did not measure students’ task values for research.

A subset of students’ value beliefs declined on average but were still positively associated with research career intentions. Specifically, students who ended their research semester enjoying research more and seeing it as more personally important reported stronger intentions to pursue a research career, although these beliefs were not uniquely associated with other intentions. These associations are meaningful given how stable students’ career intentions were. Students entered research with strong career intentions, which changed little on average and were by far the strongest predictor of their career intentions at the end of the semester (β = .47–.51). Yet stability on average masked change among individual students. Average change describes how students shifted as a group, whereas these associations describe whether students whose beliefs ended higher or lower than their peers also differed in their plans. A one standard deviation difference in end-of-semester personal importance was associated with about one-third of a standard deviation difference in research career intentions (β = .31, 95% CI [.06, .57]). The corresponding difference for intrinsic value was about one-fifth of a standard deviation in research career intentions (β = .18, 95% CI [.04, .31]). The wide confidence intervals suggest these associations could be small or substantial.

There are at least two plausible explanations for these results. First, SEVT proposes that the value individuals place on a task is more closely linked to their choices about it, while their competence-related beliefs are more closely linked to how well they perform (reviewed in Eccles & Wigfield, 2020). A student can become more confident in their ability to design, conduct, and interpret experiments and still decide that research is not for them. Consistent with this proposition, intrinsic value and personal importance were more strongly associated with research career intentions than research self-efficacy was. We did not measure students’ research performance, however, so we could not test the other half of the proposition. Future research could do so by measuring research self-efficacy and task values alongside both career intentions and research performance. Research self-efficacy may also relate to intentions indirectly, by shaping how much students value research (Wigfield & Eccles, 2000), a pathway that our models of unique associations would not detect. Second, our items asked about confidence in specific research tasks. Students may answer such items with research as a whole in mind, but the items may still capture less than an expectancy for success as a researcher (Bong & Skaalvik, 2003; Muenks et al., 2018). Future research could measure both to determine which is more closely associated with students’ career intentions.

Notably, students’ beliefs about research were not uniquely associated with their intentions to pursue a graduate degree or a career in science. This specificity is consistent with SEVT’s proposition that beliefs about a particular task relate most closely to choices about that same task (Bong, 2001; Wigfield & Eccles, 2000). Many biology students aspire to careers in medicine, teaching, or industry that involve little research, and they may pursue these paths regardless of their research-related beliefs. Intentions to pursue a science career were also concentrated at the top of the scale, which limited the variation any belief could explain. Our findings parallel evidence that college students’ motivation for a course and their motivation for a career develop largely separately and relate to different outcomes (Rosenzweig et al., 2026). These findings offer further support that beliefs about research and beliefs about science should be measured and interpreted separately.

Students’ enjoyment of research declined on average over the semester (*d_z_ =* –0.39). These declines resemble those documented across science courses and the college years (Benden & Lauermann, 2022; Robinson et al., 2019; Totonchi et al., 2021), although without a comparison group we cannot determine whether research slowed, matched, or accelerated them. A decline in enjoyment is not necessarily a sign that a research experience failed. Students change career plans both because they become disenchanted with one path and because they are attracted to another (Rosenzweig et al., 2021), and research experiences may help some students learn that research is not for them.

The associations we observed between beliefs and intentions did not differ reliably between CUREs and UREs. Although SEVT’s emphasis on situated beliefs suggested that differences between CUREs and UREs could influence which beliefs matter for students’ career plans, our results offer little support for this possibility. This may be because the precision of our comparison was limited by the smaller number of URE students. Alternatively, the link between beliefs and intentions may be influenced more by what students do in research than by the format in which they do it. Consistent with this interpretation, prior analyses showed that CURE and URE students in the parent study completed similar research tasks in similar proportions (Mendez et al., 2025). Indeed, CUREs are often designed to engage students in the same scientific practices as apprenticeship-style research (fcloss et al., 2014). Our results add to evidence that CUREs implemented over a full semester may reasonably substitute for UREs, at least in the beliefs that relate to students’ career intentions, which could open research opportunities to a larger and more diverse group of students.

Our results have implications for CURE teaching and URE mentoring. For instance, CURE instructors and URE mentors could talk openly about what it is like to be a researcher and introduce students to the variety of careers that involve research. Future research could explore the features of research that foster particular values. For instance, having choices is a well-established source of intrinsic motivation (Patall et al., 2008), and giving students choices in their questions or approaches can build their ownership of a project, which includes positive emotions about the work (Corwin et al., 2018; Hanauer & Dolan, 2014). To what extent does giving students such choices increase their enjoyment of research? Mentors who model the work and values of researchers can also help students see themselves as members of the scientific community (Hernandez, Hopkins, et al., 2018), which may make research feel more central to who they are. To what extent do faculty mentors who model this work help students see research as personally important? Finally, scholars have called for interventions that target students’ intrinsic and attainment values rather than utility value alone (Rosenzweig et al., 2022). Could such interventions be adapted and tested in research settings? Our findings also have implications for evaluation of both CURE and URE programs. Research self-efficacy is among the most commonly measured outcomes of research experiences (e.g., Hess et al., 2023; Robnett et al., 2015), and gains are often taken as evidence that an experience is “working.” Adding brief measures of students’ intrinsic value and personal importance for research, adapted from established task-value scales as we did here (Gaspard et al., 2015), would let evaluators see whether students’ growth in self-efficacy is accompanied by growing interest in research, which is more closely tied to their research career intentions.

Several limitations qualify our conclusions. First, our correlational design lacked a no-research comparison group, so we cannot attribute changes in beliefs to research experiences or infer that beliefs caused intentions. Students who already planned research careers may have engaged in ways that sustained their enjoyment, and a productive project or supportive mentor could favorably influence both students’ values and their intentions. Second, end-of-semester beliefs and intentions were also reported during the same semester and on the same survey, which could inflate their association. Students whose plans firmed up during the semester may have come to value research more as a result. Third, each intention was measured with a single item and intentions to pursue a science career showed a ceiling effect. In addition, several task values were highly correlated, which limits how cleanly their unique associations can be distinguished. Finally, we only measured beliefs over the course of one semester, and effects of research on career intentions have been best documented for students who do research over multiple semesters (Hernandez, Woodcock, et al., 2018; Rodenbusch et al., 2016).

Undergraduate research is thought to keep students in science by motivating them, but SEVT suggests that it matters which motivational beliefs change. This work takes a step toward identifying which motivation-related beliefs are associated with students’ career intentions during research experiences. On average, students became more confident in their research skills over a semester of research, even as their enjoyment and personal importance of research declined. Yet enjoying research and finding it personally important were uniquely associated with stronger intentions to pursue research careers. For the many biologists who mentor undergraduate researchers or teach CUREs, our findings suggest attending not only to fostering students’ belief that they can do research, but also to whether they enjoy it and find it personally meaningful.

